# Spatial Remodeling Programs Associate with Distinct Fibroblast States in Human Rotator Cuff Tendinopathy

**DOI:** 10.64898/2026.12.16.774650

**Authors:** Jessica E Ackerman, Nicole Dvorak, Yao Jiang, Mandy Jayne Peffers, Emily Clarke, Alzbeta Chabronova, Kim S Midwood, Anna Hoyle, Kim Wheway, Lois Vesty-Edwards, Katherine Bates, Sarah Salmon, Simon Hurst, Andrew Titchener, Chris Little, Alex Woods, Steve Gwilym, Andrew J Carr, Jonathan L Rees, Stephanie G Dakin

**Author notes:** Correspondence to &.

## Abstract

Tendinopathy is characterized by persistent extracellular matrix (ECM) dysregulation and fibroblast activation, yet the spatial relationships between these processes remain poorly understood. Here, quantitative proteomics and high-resolution spatial transcriptomics are combined to investigate molecular and cellular organization in comparator and tendinopathic human supraspinatus tendons. Proteomic analysis reveals disease-associated alterations in ECM composition, while spatial factorization identifies eight spatially patterned transcriptional programs associated with distinct biological processes, including homeostasis, collagen organization and remodeling, mechanosensing, and innate immune response. Notably, tendinopathic tissues exhibit reduced representation of homeostatic and remodeling-associated programs, along with increased representation of collagen-organization and innate immune programs. Fibroblast-specific transcriptional analysis further reveals heterogeneous activation states, with inferred trajectories diverging into 3 distinct late-stage programs characterized by *HMGA2, TGFBI*, and *CHI3L2* expression. Fibroblast states exhibit differential associations with spatial molecular programs, including preferential association of late-state fibroblasts with the remodeling-associated niche. These findings suggest that failed tendon remodeling involves alterations in spatially organized ECM niches, and that these local molecular environments may influence cell fate. Collectively, this study emphasizes that localized ECM niches may provide a novel target for modulating fibroblast behavior and promoting reparative tendon remodeling.

## Introduction

Tendons are dense connective tissues that convey mechanical forces from muscle to bone, facilitating daily movement. During homeostasis, tendons are composed of highly organized, aligned collagen fascicles capable of withstanding high tensile loads[1]. Tendinopathy is a chronic tendon pathology characterized by pain and limited range of motion and can predispose tendons to acute rupture. Histologically, we observe cellular and molecular alterations such as increased vascularization and matrix disorganization, indicative of an impaired tissue remodeling response[2-4]. Treatment of tendinopathies is limited, with physical therapy and surgical repair approaches often failing to restore tendon function, and no biological alternatives available [5]. A more comprehensive understanding of the cellular and molecular processes underlying failed tendon remodeling is critical to inform the development of targeted biological interventions.

Transcriptomic and proteomic analyses have identified broad alterations in ECM composition and inflammatory signaling in tendinopathic tissues[6, 7]. More recently, single-cell transcriptomic studies have shown substantial heterogeneity among tendon stromal populations, identifying distinct fibroblast states associated with tissue homeostasis, injury responses, and pathological matrix remodeling [8, 9]. These findings have advanced our understanding of the cellular populations contributing to tendon pathology. However, the identification of distinct transcriptional states does not fully describe how these populations relate to the surrounding tissue environment, or whether similar states may participate in different remodeling processes depending on their local molecular context.

Emerging evidence from spatial transcriptomic studies suggests that local tissue microenvironments are important regulators of fibroblast identity and behavior. In rheumatoid arthritis, endothelial-derived Notch signaling establishes spatial gradients of fibroblast identity, demonstrating that local signaling environments can influence stromal cell differentiation and disease-associated functions [10]. Recent spatial atlases of human tendon have similarly identified anatomically restricted fibroblast populations with distinct transcriptional programs, highlighting the importance of tissue microanatomy in defining fibroblast heterogeneity[11, 12]. Despite these advances, the relationships between spatially organized ECM-associated molecular programs and fibroblast activation states in human rotator cuff tendinopathy remain incompletely understood.

Here, we hypothesised that ECM-associated transcriptional programs exhibit distinct spatial relationships with fibroblast activation states, and these associations are altered in tendinopathic tissues. To investigate this, we integrated quantitative proteomics, histological analysis, and high-resolution spatial transcriptomics in both comparator and tendinopathic human supraspinatus tendons. We identified spatially-defined molecular programs associated with disease state and identified heterogeneous fibroblast transcriptional states exhibiting distinct associations with these spatial programs. Together, these findings suggest that alterations in the local molecular environment of activated fibroblasts may represent an important hallmark of failed tendon remodeling.

## Results

### Human rotator cuff tendinopathy is characterized by altered matrisome composition

To define molecular changes associated with human tendinopathy, we analyzed supraspinatus tendon tissues from comparator and disease cohorts using quantitative proteomics and high-resolution spatial transcriptomics (**Figure 1A**). Principal component analysis suggests partial separation of proteomic profiles by condition, with greater dispersion among comparator samples (**Figure 1B**). Quantitative proteomic analysis revealed a shift in matrisome composition from comparator to tendon tear, characterized by relatively increased contribution of structural collagens and reduced abundance of glycoproteins, consistent with altered ECM organization and remodeling (**Figure 1C**). At the individual protein level, these changes involved multiple ECM structural and regulatory proteins associated with tendon homeostasis and tissue remodeling, indicating selective reorganization of the tendon matrisome (**Figure 1D**). Histologic assessment demonstrated disruption of the tissue architecture in tendinopathic tendon, while immunofluorescence revealed heterogeneous distribution of THBS4 and COL1 (**Figure 1F, Supplemental Figure 1C**). Together, these findings indicate that tendinopathy is characterized by both altered matrix composition and spatially heterogeneous organization, motivating spatial analyses to determine how these regional differences relate to local cellular and molecular programming.

**Figure 1.**
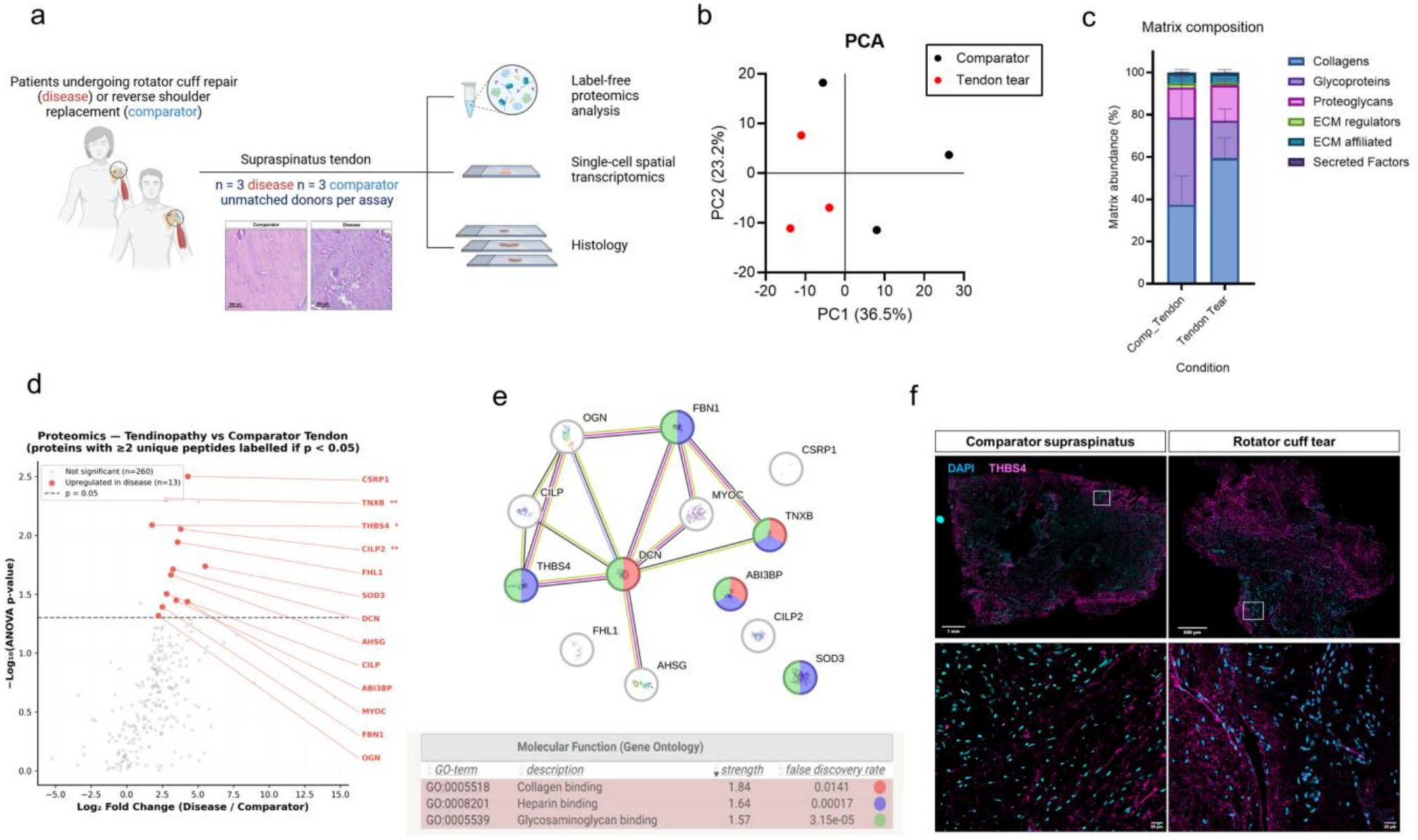
Experimental overview and proteomic characterization of human supraspinatus tendinopathy. a) Supraspinatus tendon was collected from patients undergoing rotator cuff repair (disease) or reverse shoulder replacement (comparator). Three independent supraspinatus donor cohorts (disease or comparator) were analyzed using complementary but unmatched techniques: label-free quantitative proteomics (n = 3 per condition), single-cell spatial transcriptomics (n = 3 comparator, n = 3 disease), and histology (n = 3 per condition). Representative H&E images shown (comparator, left; disease, right). b) Proteomic PCA revealed partial condition-based segregation along with substantial donor heterogeneity in comparator samples. c) Quantitative proteomic analysis between conditions, demonstrating relative proportion of families of ECM-related proteins between each. d) Volcano plot of quantitative proteomic differences between disease and comparator tendon. The x-axis shows log2 fold change (disease/comparator) and the y-axis shows −log10 adjusted *P* value. Proteins detected with at least two unique peptides are shown; proteins meeting the significance threshold are highlighted, and selected differentially abundant proteins are labeled. Positive fold-change values indicate enrichment in disease tendon and negative values indicate enrichment in comparator tendon. e) Representative immunofluorescence for DAPI/cyan and COL1A1/red in comparator supraspinatus (top) and rotator cuff tear (bottom) tendon. Images are shown for individual biological replicates from each condition. Scale bars = 500um or 1mm as noted. f) Representative immunofluorescence for DAPI/cyan and THBS4/magenta in comparator supraspinatus (left) and rotator cuff tear (right) tendon. Top, whole-section overview (scale bar = 500 μm or 1 mm as noted) with region of interest (white box) shown at higher magnification below (scale bar, 20 μm).

### Spatial transcriptomics identifies functionally distinct tendon niches

Leveraging spatial transcriptomics and factorization analysis, we identified eight spatial factors representing distinct biological programs within tendon tissue. Differential gene expression (Figure 2A) and functional pathway analysis (**Figure 2B**) were the basis of factor annotation as homeostatic, collagen organization, remodeling, mechanosensing, metabolism, fibrotic, innate immune response, and proliferative programs. These annotations were supported by characteriztic marker expression, including *SPARCL1/HLA-B/B2M* in the F00 homeostatic program, *COL1A1/COL1A2/COL3A1* in the collagen organization program, *POSTN/FRZB/ANGPTL7* in the remodeling program, *FN1/HTRA1/CHI3L2* in the fibrotic program, and *MARCO/FOLR2/CD74* in the innate immune program (**Figure 2A**). Interestingly, the remodeling program demonstrated enrichment in pathways associated with immunoregulatory functions, such as MHC class I protein complex, and antigen processing and presentation, along with genes related to vascular inflammation (*ANGPTL7/IGFBP6*) (**Figure 2B**). Together, this suggests that the remodeling gene program is not restricted to matrix remodeling and may additionally include roles in vascular-associated or immunoregulatory processes. Factor mapping demonstrated that these spatial programs were not uniformly distributed, instead forming localized niches within the disease tendon tissue **(Figure 2C**). Collectively, this analysis reveals that both comparator and tendinopathic tendons are organized into spatially resolved niches, defined by functionally distinct gene programs.

**Figure 2.**
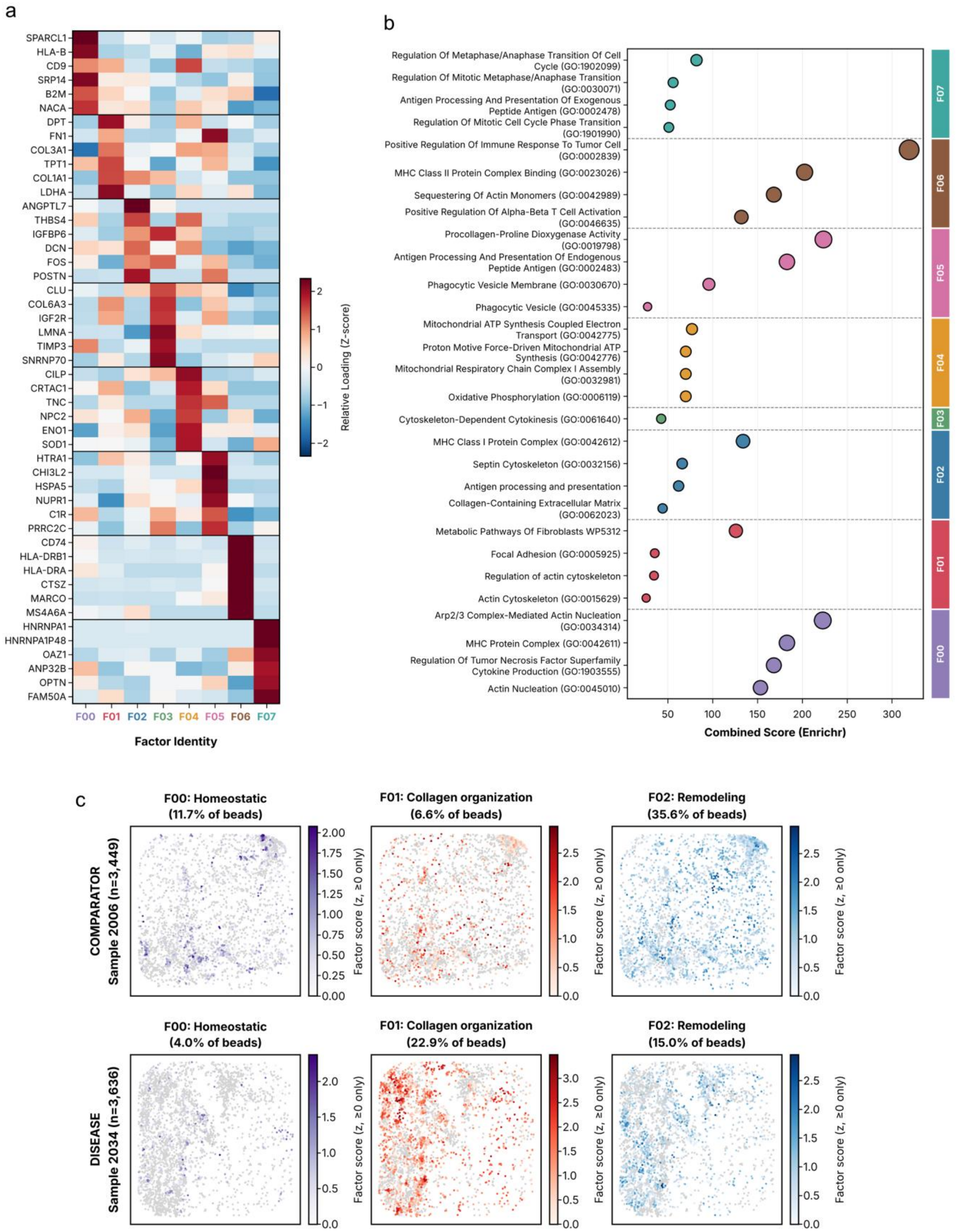
Spatial transcriptomics resolves distinct tendon niches. a) Factor-specific marker genes are organized into a heatmap of the top 6 genes most specific to each of the 8 mNSF spatial factors (F00–F07), selected from the full gene loading matrix by z-score to identify genes with the highest relative specificity to a given factor. Color indicates relative loading (Z-score) of each gene across factors. b) Functional annotation of mNSF spatial factors, done with Enrichr analysis (GO Biological Process, GO Cellular Component, GO Molecular Function, KEGG, WikiPathway), performed independently on each factor’s top-ranked genes. For each factor, terms were filtered to those matching a curated keyword list corresponding to ECM/structural, mechanosensing/cytoskeletal, immune, metabolic, and proliferative biology (see Methods). The top 4 significant (p adj<0.05) terms per factor are shown, assigned sequentially by factor (F00→F07) with terms already claimed by an earlier factor excluded from subsequent factors to minimize redundant display of broadly-shared terms. Dot size reflects gene ratio (overlap/term size); color indicates factor identity (bar, right). Combined Score indicates Enrichr metric (log p-value × odds ratio). c) Representative spatial activity maps for the F00 homeostatic, F01 collagen-organization, and F02 remodeling factors in individual tendon sections. Each bead is colored according to its inferred factor activity, demonstrating spatially restricted distribution of transcriptional programs within the tissue. Percentages above each map indicate the proportion of beads for which the indicated factor was the dominant mNSF program.

### Tendinopathy is associated with reorganization and loss of spatial remodeling programs

To uncover disease-associated programs and examine the spatial-molecular pathogenesis of tendinopathy, we performed factor enrichment analysis per condition. Comparison of disease and comparator samples revealed relative loss of the homeostatic (F00, FC: -6.19X) and remodeling (F02, FC: -3.01x) programs in diseased tissue, along with enrichment of collagen organization (F01, FC: +1.56x) and innate immune response (F06, FC: +1.96x) (**Figure 3A**). To confirm that these directional effects were not driven by outlier effects, we assessed the fraction of beads per individual donor sample for which each factor was dominant (**Figure 3B**). For most factors, the direction of the group-level effect was seen in at least two of three donors, with outliers observed in the metabolic (F04), fibrotic (F05), and innate immune response spatial gene programs (F06) (Supplemental Figure 3). To evaluate whether these transcriptional programs were found at the protein-level, we stained comparator and tendinopathic tissue with antibodies corresponding to top marker genes present in the remodeling program. POSTN and THBS4 were found to associate preferentially in close proximity in comparator tissues (**Figure 3C**). Intriguingly, signal overlap was found predominantly in areas of tissue alignment, supporting the concept of the remodeling gene program role in matrix organization. To determine the relationship between vasculature and niche localization, we first identified bead clusters with a perivascular signature and then ranked factor distance from each inferred vessel (**Supplemental Figure 3C, D**). The remodeling and metabolism programs tended to localize further away from the nearest vessel, with factor score increasing over distance, while the innate immune program showed the inverse relationship (Supplemental Figure 3E, F). Given that detectable perivascular regions were present in only one sample per condition, these observations are descriptive in nature, but merit further investigation.

**Figure 3.**
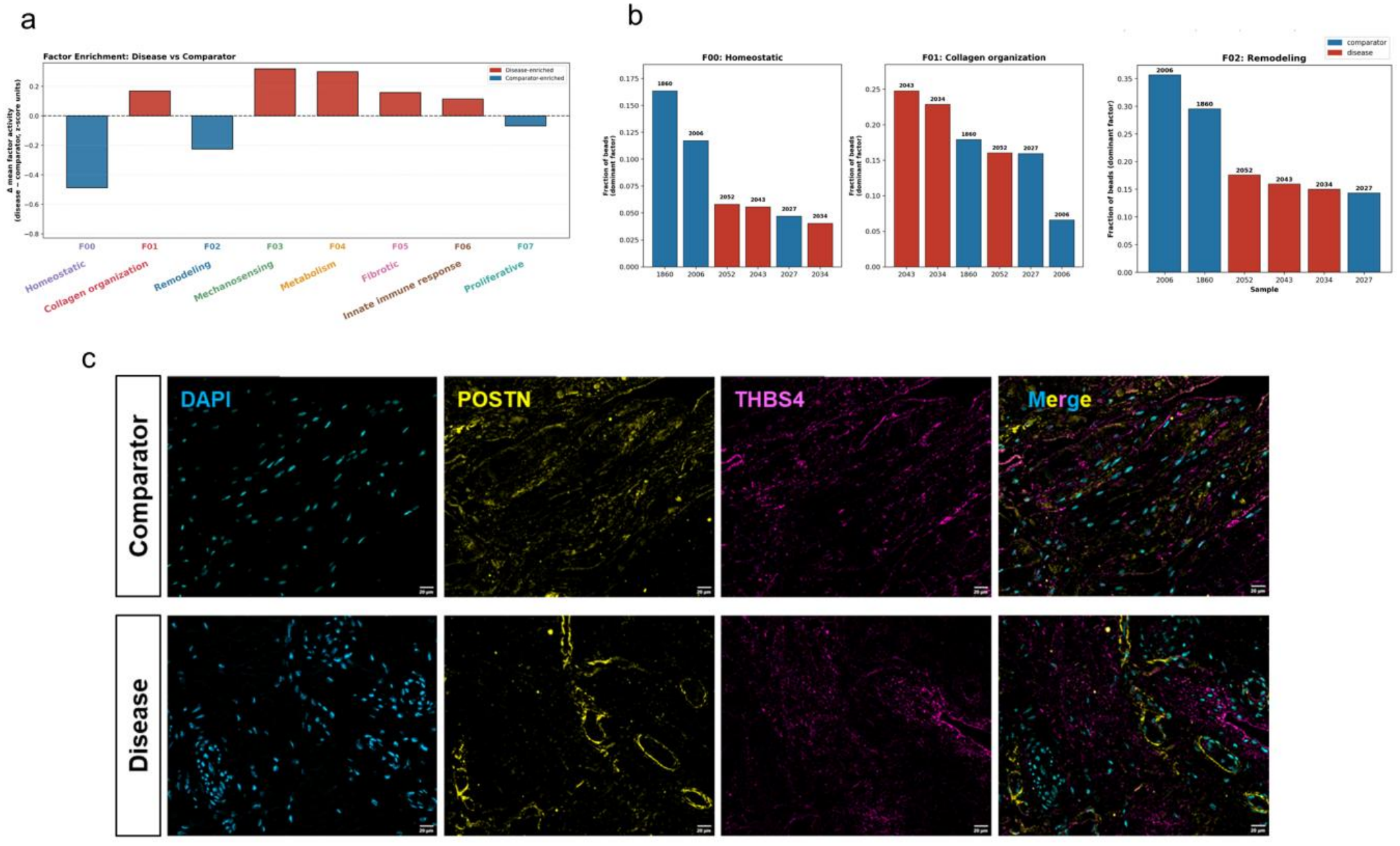
Tendinopathy is associated with reorganization of spatial niches. a) Factor enrichment analysis comparing tendinopathic and comparator tendon. Bars show the difference in mean factor activity between disease and comparator samples (Δ mean activity; z-score units) for each mNSF spatial factor. Positive values indicate relative enrichment in disease and negative values indicate relative enrichment in comparator tissue. Directional trends were observed across factors but did not reach statistical significance at the biological-replicate level (linear mixed-effects model; *n* = 3 samples per group). b) Donor-resolved representation of selected spatial niches. For each sample, bars indicate the fraction of beads for which the specific mNSF factor was the dominant spatial program. F00 (Homeostatic), F01 (Collagen organization), and F02 (Remodeling) are shown to illustrate donor variability underlying the condition-level trends in panel A. F02 was more prevalent in two of three comparator donors than in disease samples, whereas one comparator donor exhibited lower F02 representation, demonstrating biological heterogeneity within the comparator group. c) Representative immunofluorescence of comparator and tendinopathic supraspinatus tendon stained for DAPI/cyan, POSTN/yellow, COL1A1/grey, and THBS4/magenta, with merged channels shown at right. The distribution of matrix-associated proteins shows tissue architecture corresponding to the spatially organized remodeling program (F02). Scale bar = 20 μm.

### Human tendon fibroblasts occupy transcriptionally heterogeneous activation states

Next, we sought to more thoroughly investigate the cellular component of supraspinatus tendinopathy. Spatially variable genes were utilized for dimensionality reduction to create a whole-tissue UMAP, with 12 distinct clusters (**Supplemental Figure 4A**). While the majority of these clusters displayed at least one highly differentially expressed gene to distinguish them (**Supplemental Figure 4B, C**), the bulk of cells across clusters shared common fibroblast markers [*DCN/LUM/COL1A1/SPARC/COMP*] (**Supplemental Figure 4D, E**). Thus, we used well-known markers to exclude non-fibroblastic cells – including macrophages, T cells, endothelial cells, and pericytes – and establish a fibroblast-only UMAP for further analyses (**Supplemental Figure 4F, Figure 4A**). Both condition- and donor-specific cells were well distributed throughout each cluster (**Figure 4B, C**). Fibroblast clusters exhibited distinct transcriptional programs despite broad expression of shared stromal markers (**Figure 4D**). Functional enrichment further demonstrated heterogeneity in extracellular matrix organization, signaling, immune-associated, and remodeling processes across clusters (**Figure 4E**). However, substantial overlap among these programs suggests that clusters represent related fibroblast activation states rather than discrete cell identities, motivating trajectory-based analysis of their relationships.

**Figure 4.**
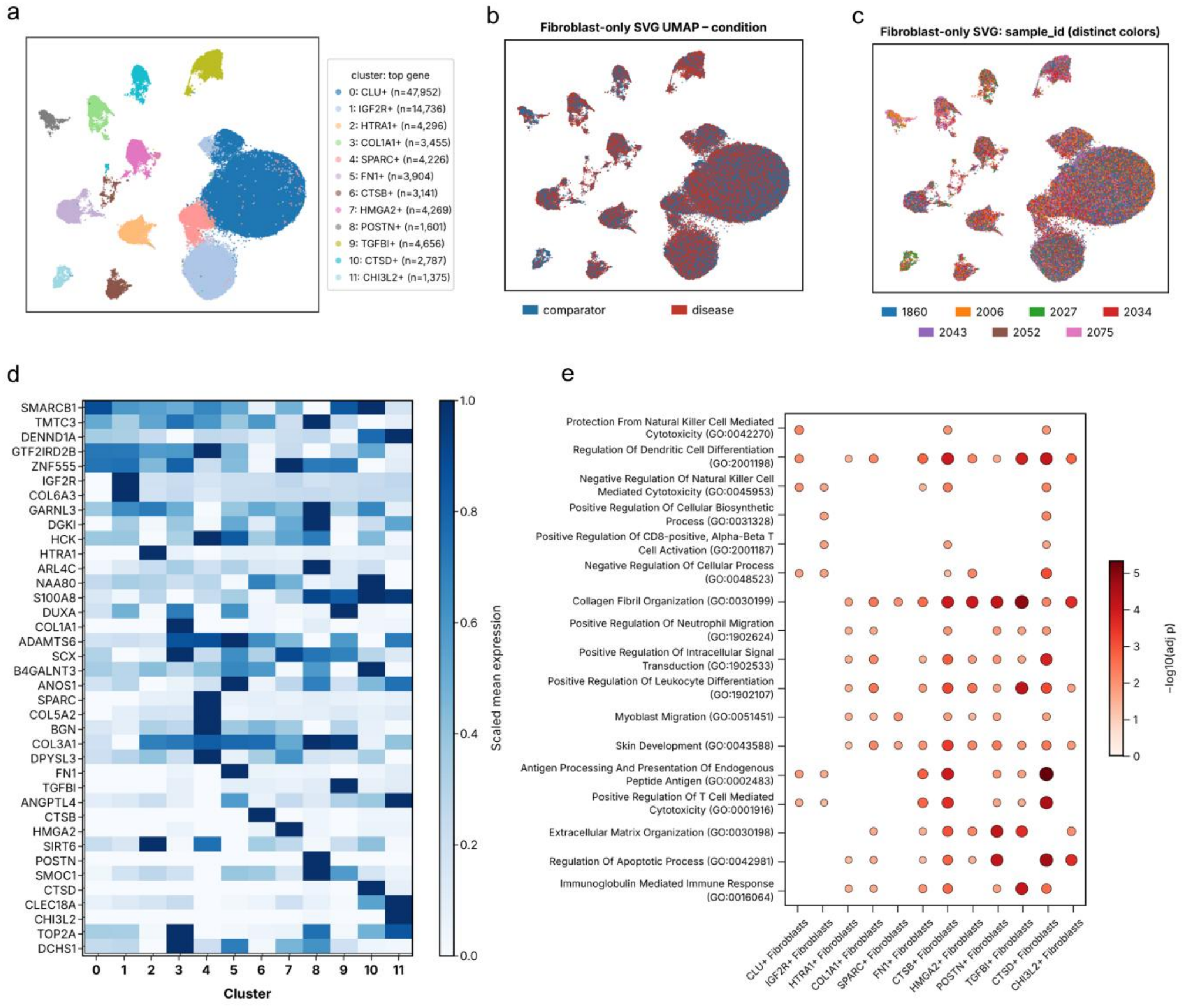
Human tendon fibroblasts comprise transcriptionally heterogeneous states. a) UMAP of the fibroblast-enriched spatial transcriptomic subset following exclusion of beads with convincing non-fibroblast lineage signal (see Supplemental data). Dimensionality reduction was performed with fibroblast-specific spatially variable genes (SVGs; 2,003 genes), identifying 12 transcriptionally distinct fibroblast clusters by Leiden clustering. b) Fibroblast UMAP colored by clinical condition (comparator or disease/tendinopathy), demonstrating representation of both conditions across the fibroblast transcriptional landscape. c) UMAP colored by individual donor, showing contributions from multiple donors across fibroblast states. d) Heatmap of the top upregulated marker genes for each fibroblast cluster. Values represent scaled mean gene expression within each cluster and depict distinct extracellular matrix, remodeling, inflammatory, and stromal transcriptional programs across fibroblast states. e) Gene Ontology Biological Process enrichment of cluster-associated genes. Dot size and color indicate enrichment significance (−log10 adjusted P value), highlighting functional heterogeneity among fibroblast states, including differences in collagen/ECM organization, cell signaling, inflammatory/immune-associated programs, and cellular remodeling processes. e) Pseudotemporal expression of representative branch-associated genes immediately following the shared branch point. CHI3L2 increased preferentially along the trajectory towards cluster 11, HMGA2 transiently increased along the cluster 7 trajectory, and TGFBI increased along the cluster 9 trajectory. f,g) Expression dynamics of genes along each post-branch trajectory illustrates coordinated transcriptional programs shape fibroblast pseudotemporal states.

### Fibroblasts progress through a shared quiescent state before diverging into distinct late state programs

To illustrate fibroblast state progression within supraspinatus tissues, we next applied diffusion pseudotime trajectory (DPT) analysis, using Cluster 0 as the homeostatic root. Fibroblasts were ordered along a pseudotemporal state trajectory starting from quiescent, then intermediate, and finally a terminal, or late-stage fibroblast state (**Figure 5A**). Transcriptional shifts over pseudotime reveal that the quiescent state is characterized by a rapid loss of *CLU* and *IGFBP6*, intermediate by a sharp increase in *HTRA1* expression and smaller increases of *CTSB* and *COL3A1*, and the late-stage experiences stepwise peaks in *FN1, TGFBI, HMGA2, COL1A1*, and *CTSD* (**Figure 5B**). To determine whether fibroblast progression followed a shared trajectory or diverged into distinct downstream programs, we next performed partition-based graph abstraction (PAGA) analysis. PAGA connectivity suggested an early shared trajectory involving clusters 0, 1, and 4, followed by divergence toward three late-state programs terminating in cluster 7/*HMGA2+*, 9/*TGFBI+*, or 11/*CHI3L2+* (**Figure 5 D,E,F**). These endpoints are characterized by tightly controlled coordinated increases and decreases in specific branch-associated genes (**Figure 5G**). Collectively, this suggests that during tendon pathology, fibroblasts exist on a pseudotemporal spectrum, with three distinct late-state programs.

**Figure 5.**
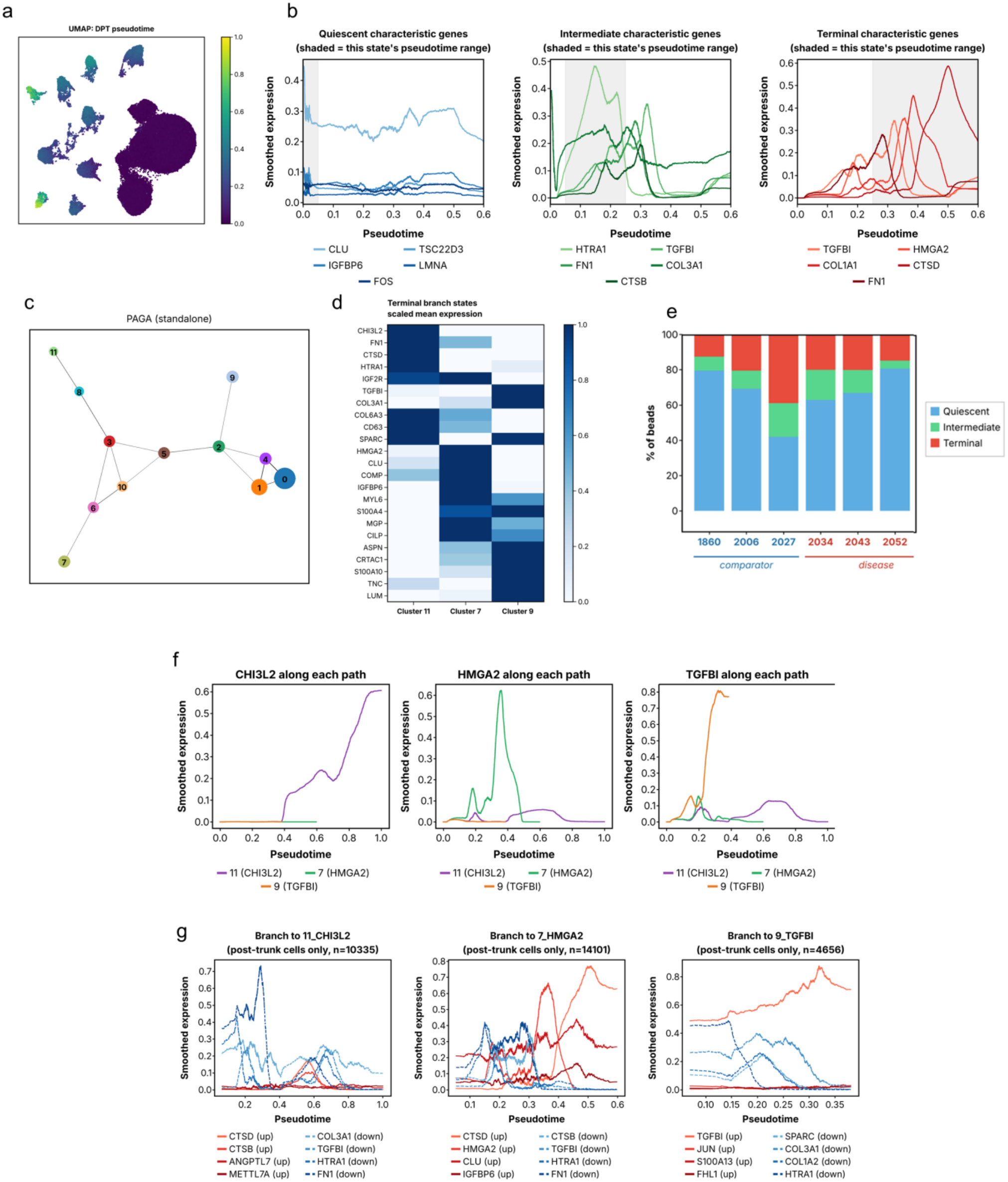
Fibroblasts progress through transcriptionally distinct states and diverge into multiple late-state programs. a) UMAP of fibroblast-enriched beads colored by diffusion pseudotime (DPT), calculated from a homeostatic fibroblast root, demonstrating progression from early/quiescent to later transcriptional states. b) Expression of representative genes associated with quiescent, intermediate, and late pseudotime states. Quiescent-associated genes were preferentially expressed early in pseudotime, intermediate-state genes demonstrated transient expression, and late-state genes increased during later stages of pseudotime. c) PAGA connectivity graph of fibroblast transcriptional states, revealing a shared early-state trajectory followed by divergence toward multiple late-state branches. d) Scaled mean expression of representative marker genes across the three late branching transcriptional states (clusters 11, 7, and 9), demonstrating distinct transcriptional programs associated with each outcome.

### Fibroblast state progression is spatially organized and altered in tendinopathy

To determine whether distinct stages of fibroblast state progression were associated with specific tissue microenvironments, we evaluated enrichment of quiescent, intermediate, and late-state fibroblasts across the previously defined spatial niches. Fibroblast states showed specific spatial associations: quiescent states were enriched in the homeostatic, mechanosensing, and proliferative niches; intermediate states were preferentially found in the metabolism, fibrotic, and innate immune niches; and the late-state fibroblasts were localized in the remodeling and innate immune niches (**Figure 6A**). Together, these findings suggest that fibroblast transcriptional progression is spatially organized within the tendon microenvironment, with specific niches preferentially associated with different stages of remodeling.

**Figure 6.**
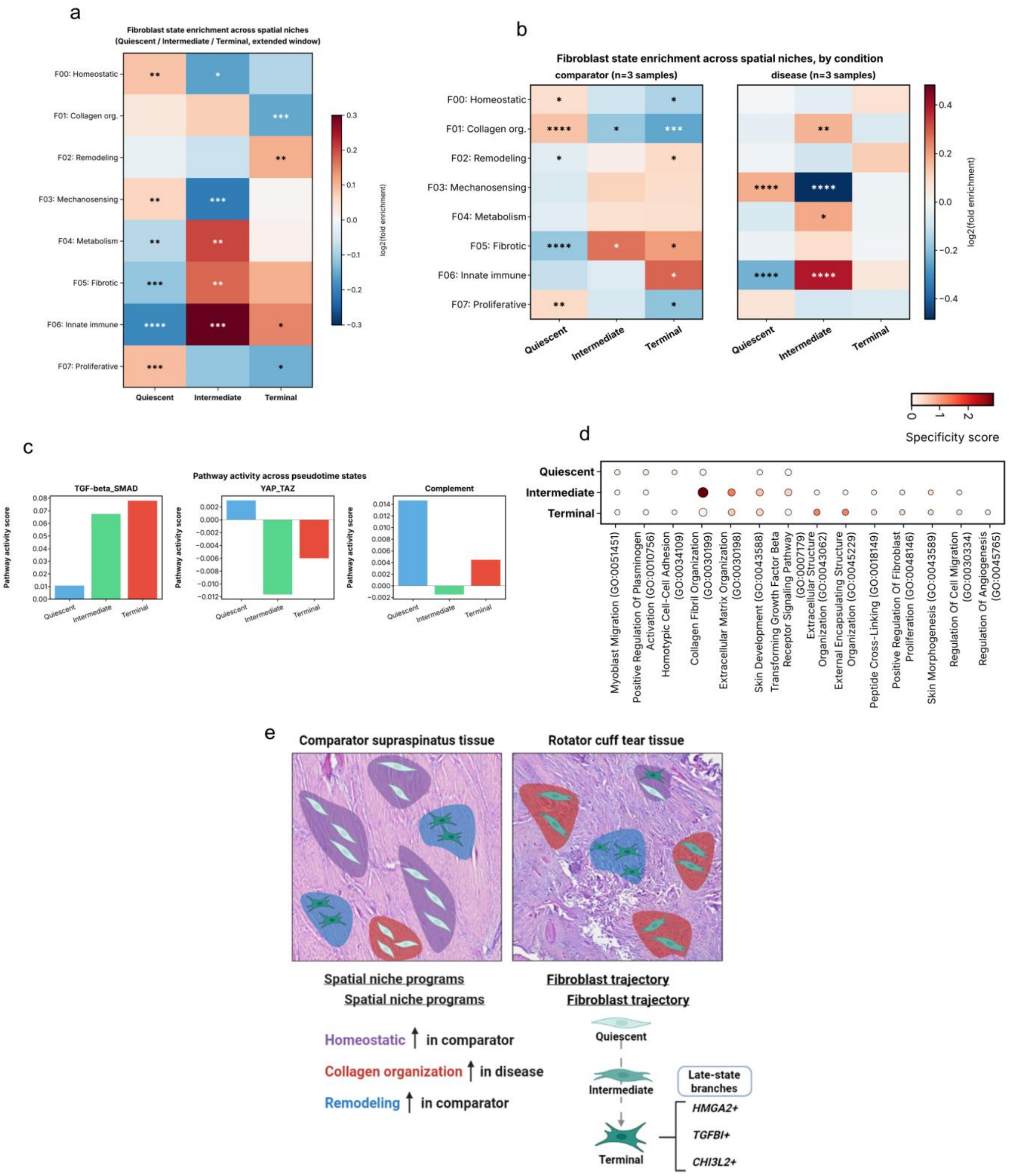
Fibroblast progression is spatially organized and altered in tendinopathy. a) Enrichment of fibroblast pseudotime states across mNSF-defined spatial niches. Fibroblast-enriched beads were classified as quiescent, intermediate, or late-state according to pseudotime analysis, and enrichment within each spatial factor calculated across the combined dataset. Color indicates log2 fold enrichment, with positive values indicating preferential association and negative values denoting depletion; asterisks indicate statistical significance. b) Fibroblast state niche associations stratified by clinical condition. Enrichment of quiescent, intermediate, and late-state fibroblasts was calculated separately in comparator and disease samples, revealing condition-dependent changes in the spatial association between fibroblast states and tissue niches c) Selected pathway activity scores across quiescent, intermediate, and late fibroblast states. TGF-β/SMAD activity increased across pseudotime states, whereas YAP/TAZ activity fell during intermediate and rose slightly by terminal state, and complement-associated activity showed a biphasic response, indicating that fibroblast state progression is accompanied by coordinated changes in signaling activity. d) Gene Ontology Biological Process enrichment of state-specific fibroblast genes. Dot size represents enrichment significance (-log10 adjusted *P* value) and color indicates state specificity. Intermediate-state fibroblasts were enriched for collagen fibril organization, extracellular matrix organization, and TGF-β receptor signaling, whereas late-state fibroblasts showed enrichment for extracellular structure organization and related remodeling processes. e) Proposed model summarizing spatial regulation of fibroblast remodeling in human tendinopathy. Distinct tendon niches preferentially associate with different fibroblast states along the remodeling trajectory, and tendinopathy is associated with altered niche–state coupling, including reduced representation of a remodeling niche associated with late-state fibroblasts.

Stratification by comparator versus diseased state demonstrated that while fibroblast states were reorganized within niches depending on condition, the remodeling niche still retained its association with terminal-state fibroblasts (**Figure 6B**). To identify signaling programs associated with fibroblast state progression, we compared pathway activity across fibroblast states (**Figure 6C**). TGF-β/SMAD activity increased progressively from quiescent to late-state fibroblasts, whereas YAP/TAZ activity was reduced in intermediate and terminal states. Complement-associated activity was highest in quiescent fibroblasts, decreased in intermediate states, and partially recovered at the terminal stage, indicating that fibroblast state progression is accompanied by changes in pathway activity. Consistent with these changes, gene ontology analysis of state-specific genes identified enrichment of collagen fibril and ECM organization, whereas late-state fibroblasts were associated with broader extracellular structure organization and matrix and vascular remodeling processes (**Figure 6D**). These data imply that intermediate fibroblasts participate in active matrix assembly that shifts toward more extensive remodeling programs in late-state fibroblasts.

Collectively, these findings favor a model in which tendinopathic extracellular matrix remodeling is spatially organized within distinct tissue niches that preferentially associate with different stages of fibroblast state progression. In comparator supraspinatus tendons, the remodeling niche is preferentially associated with late-state fibroblast programs linked to ongoing matrix organization and remodeling. In tendinopathic supraspinatus tendons, reduced representation of this niche and altered niche-state coupling suggest that disruption of the spatial environment is associated with late remodeling. This disruption may contribute to persistent, incompletely resolved matrix remodeling processes that could prevent full restoration of native tendon structure.

## Discussion

Our findings extend previous observations of altered extracellular matrix (ECM) composition in human rotator cuff tendinopathy, revealing disease-associated changes in the spatial organization of regional molecular programs and their relationship with distinct fibroblast transcriptional states. In particular, we identified reduced representation of a remodeling-associated spatial program in tendinopathic tissue, characterized by genes involved in ECM organization and regulation. This program was preferentially associated with fibroblasts identified with late transcriptional states, raising the possibility that fibroblast activation is not inherently linked with pathogenesis, and that fibroblast states may have divergent outcomes on disease process depending on the local tissue environment. Together, these findings underline the importance of considering fibroblast activation within its spatial context and suggest that failed tendinopathic remodeling may involve distinctive localized alterations between ECM-associated molecular programs and fibroblast states.

The importance of spatial context in determining fibroblast identity and behavior has been increasingly recognized in other inflammatory fibrotic diseases. In rheumatoid arthritis, endothelial-derived Notch signaling has been shown to establish spatial gradients of fibroblast identity, while subsequent studies have linked spatially patterned Notch/TGF-β signaling within vascular niches to fibrogenic fibroblast programs and resistance to treatment [10, 13]. Similarly, spatial analysis of interstitial lung diseases revealed distinct microenvironments associated with divergent fibroblast fates, with glucocorticoid-sensitive, apoptosis-prone myofibroblasts linked to resolving pneumonia, and glucocorticoid-resistant, matrix-producing myofibroblasts associated with progressive IPF [14]. In chronic kidney disease, spatially restricted fibroblast and macrophage populations have been shown to engage in crosstalk promoting fibroblast differentiation toward ECM-producing myofibroblast states via WNT/β-catenin signaling [15]. Collectively, these studies demonstrate that local tissue environments can influence fibroblast behavior and disease outcomes, providing grounds for interpreting spatial associations between fibroblast states and ECM-associated molecular programs identified in human tendinopathy.

The reduced representation of the remodeling-associated program in tendinopathy is particularly interesting, given the established roles of its defining genes– *DCN, POSTN, THBS4*, and *FRZB–* in ECM organization and regulation. Decorin is a key regulator of collagen fibrillogenesis and has demonstrated antifibrotic effects through antagonism of TGF-β signaling [16, 17]. In tendon, the loss of both Decorin and Biglycan results in altered collagen fibril architecture and decreased tensile strength [18]. Similarly, THBS4 is localized to tendons at homeostasis, and its loss impedes proper collagen fibril organization in response to muscle loading [19]. ECM components are not limited only to structural roles— they may also directly influence fibroblast phenotype. Previous work has demonstrated that the matricellular protein Periostin is sufficient to promote myofibroblast differentiation during tendon healing, and its loss impedes recovery ot tendon mechanical properties [20]. However, the biochemical activity of matrix components heavily depends on their context. As an example, Decorin— typically considered an ‘anti-fibrotic’ molecule in the setting of fibrosis — is capable of promoting inflammatory signaling through TLR2/4 in its soluble form [21]. Collectively, this suggests that the remodeling program defined here may play a significant role in supporting tendon homeostatic behavior, given its reduced representation tendinopathy.

Our analysis further revealed substantial transcriptional heterogeneity among tendon fibroblasts, with pseudotime analysis suggesting a continuum of activation states diverging into three distinct late-stage programs, characterized by *HMGA2, TGFBI, and CHI3L2* expression. Previous studies have likewise identified divergent fibroblast trajectories during tendon healing and cutaneous wound repair, associated with distinct matrix regulatory and signaling programs [22, 23]. Moreover, functional heterogeneity has been observed among activated myofibroblasts in human fibrotic tissues: contractile capacity, and thereby ECM remodeling capacity, has been correlated with distinct myofibroblast transcriptional states [24]. In our study, the 3 inferred late-state branches exhibited distinct patterns of ECM-associated gene expression, also suggesting differences in matrix-remodeling functions. Although the functions of these fibroblast states in human tendinopathy remain unknown, studies in other fibrotic tissues provide insight into the potential roles of branch-associated genes. *HMGA2* is a chromatin protein with a critical role in embryonic stem cell differentiation[25], and has previously been implicated in fibroblast migration and invasion in pulmonary fibrosis[26], while *TGFBI* has recently been shown to promote hepatic stellate cell activation through αVβ3-FAK-STAT3 signaling in experimental liver fibrosis [27]. Additionally, *CHI3L2* expression is induced in fibroblasts by inflammatory stimuli [28], and *CHI3L2* has recently been identified as a regulator of inflammatory responses in psoriasis [29] and contributes to airway ECM remodeling in allergic asthma [30]. Together, these findings support the concept of functional diversity of activated fibroblast populations in tendinopathy, each with potentially distinct contributions to remodeling processes.

Importantly, fibroblast transcriptional states exhibited distinct spatial associations with the molecular programs identified in our analysis, and these relationships varied between comparator and tendinopathic tissue. For example, the collagen-organization program (F01), characterized by *COL1A1, COL1A2*, and *COL3A1*, was positively associated with quiescent fibroblasts in comparator tissue, but with intermediate-state fibroblasts in tendinopathy. Similarly, the innate immune program (F06), enriched in *MARCO, FOLR2*, and *CD74*, was associated with late-state fibroblasts in comparator tissue, whereas intermediate states exhibited a particularly strong association in disease. These findings suggest that disease context is associated with a specific arrangement of fibroblast transcriptional states, even in molecularly similar tissue environments. Notably, late-state fibroblasts were also preferentially associated with the remodeling program (F02), particularly in comparator tissue, despite the reduced representation of this program in tendinopathy. Recent studies of human tendon have similarly identified spatially restricted fibroblast populations with distinct matrix-associated transcriptional programs and responses to mechanical loading [11, 31]. Collectively, these observations suggest that tendon pathology may involve altered spatial relationships between molecular programs and fibroblast activation states, rather than a uniform shift toward a single pathogenic fibroblast phenotype. Whether these associations reflect functionally distinct local environments or changes in cellular composition remains to be established.

Several limitations of this study should be acknowledged. The relatively low transcript recovery with spatial transcriptomic techniques is a known challenge with acellular, matrix-rich tendon tissues [32, 33], and the slide seq technology used for this study is no exception. A median of approximately 150 unique molecular identifiers (UMIs) were recovered per bead, limiting the resolution of transcriptional programs and precluding more granular analyses, such as robust inference of cell-cell communication. Furthermore, the relatively small number of biological replicates (n = 3 per condition) limits the ability to account for inter-donor heterogeneity. The identification of fibroblast activation trajectories and their associations with spatial niches was based on computational inference, and therefore does not establish functional cell-state transitions or direct interactions between fibroblasts and their local microenvironments. Additionally, the endpoint nature of this study prevents determination of the temporal relationships between niche organization, fibroblast activation, and disease progression. Finally, given the relatively older age of comparator tissue donors and imbalance in donor sex between conditions, we cannot exclude the possibility that age- or sex-related changes in tendon composition and transcriptional regulation contribute to observed differences between conditions[12, 34]. Future studies incorporating larger, age- and sex-matched cohorts, greater depth of spatial profiling, and functional validation will be necessary to establish the roles of these molecular niches and fibroblast behavior in tendon remodeling.

Collectively, these findings suggest that failed remodeling in human rotator cuff tendinopathy is linked to altered spatial relationships between ECM composition and fibroblast transcriptional states. In particular, the reduced representation of a remodeling-associated program that preferentially associates with late-state fibroblasts raises the possibility that local molecular environments influence the functional outcomes of fibroblast activation and resulting behavior. This work provides a framework for development of therapeutic strategies targeting ECM-associated niches to modulate fibroblast behavior and promote reparative over pathological tendon remodeling.

## Methods

### Sample Collection

Comparator adult supraspinatus tissue samples were collected from male and female patients undergoing shoulder arthroplasty (age range 61-80 years), and tendinopathic samples from patients undergoing rotator cuff repair (age range 34-60 years). Unmatched cohorts were used for mass spectrometry (n=3 comparator, n=3 disease), and spatial transcriptomics (n=3 comparator, n=3 disease). Selection of samples was constrained by availability of surgically acquired human tendon tissues. Where possible, efforts were made to adequately represent both sexes, but given the limited number of replicates, sex-stratified analyses were not performed.

### Mass spectrometry

Tissue samples were mechanically disrupted and subjected to enzymatic deglycosylation using chondroitinase (Merck Sigma-Aldrich, C3667, Darmstadt, Germany) digestion for 6 h at 37°C. Proteins were subsequently extracted by incubation in 4 M guanidine hydrochloride for 48 h at 37°C with agitation. Following centrifugation, the soluble protein fraction was collected and protein concentration determined using the Pierce™ 660 nm Protein Assay.

For proteomic analysis, 100 μg of protein from each sample was adjusted to a final volume of 500 μL in 25 mM ammonium bicarbonate (AmBic). Proteins were captured using StrataClean™ resin beads (Agilent Technologies, Santa Clara, CA, USA) through three sequential binding and washing cycles before resuspension in 160 μL AmBic. Protein digestion was performed using a modified filter-free bead-based protocol as previously described[35]. Briefly, samples were denatured with 1% (w/v) RapiGest SF at 80°C for 10 min, reduced with dithiothreitol (DTT) and alkylated with iodoacetamide (IAA) in the dark for 30 min at room temperature. Residual IAA was quenched with DTT prior to enzymatic digestion. Proteins were digested using Trypsin/Lys-C (Promega) overnight at 37°C with agitation, followed by a second enzyme addition and incubation for a further 2 h.

Digestion was terminated by addition of trifluoroacetic acid (TFA), and samples were centrifuged at 13,000 × g for 15 min at 4°C to remove insoluble material. The peptide-containing supernatants were transferred to low-binding tubes for LC-MS/MS analysis.

Peptide samples (2.5 μg per injection) were analyzed using an UltiMate™ 3000 nanoLC system coupled to a Q Exactive™ Hybrid Quadrupole-Orbitrap Mass Spectrometer (Thermo Fisher Scientific). Peptides were separated using a 60 min chromatographic gradient and analyzed in positive ion electrospray mode using a data-dependent acquisition workflow. Full MS scans were acquired over an m/z range of 300-2000 at a resolution of 70,000 (at m/z 200) with an automatic gain control target of 1 × 10^6^ ions. The ten most abundant precursor ions with charge states ≥2 were selected for higher-energy collisional dissociation fragmentation. MS/MS spectra were acquired at a resolution of 35,000 with a normalized collision energy of 30% and dynamic exclusion set to 20 s.

Additional instrument settings included a spray voltage of 1.9 kV, capillary temperature of 250°C, isolation window of 2 Da and an MS/MS ion selection threshold of 1 × 10^4^ counts.

Raw data files were converted to Mascot Generic Format and searched using Mascot (Matrix Science) against the UniProtKB/Swiss-Prot reviewed weekly human protein database. Search parameters included tryptic specificity with up to two missed cleavages, a precursor mass tolerance of 10 ppm and fragment mass tolerance of 0.01 Da. Carbamidomethylation of cysteine was specified as a fixed modification, while oxidation of methionine, lysine and proline residues was included as variable modifications. Protein identifications were accepted based on Mascot significance thresholds and downstream analyses were performed using the resulting protein identification lists.

Matrix analysis was done with comparable settings as described above using the LBR-MBR workflow in FragPipe (v23) against the UniProt/SwissProt human database with added decoys and known contaminants containing 40936 sequences (50% decoys). Extracellular matrix proteins were identified using MatrisomeDB[36].

### Slide seeker spatial transcriptomics

Spatial gene expression profiling was performed using curio seeker slide-seq tiles, enabling transcriptomic capture of 3 x 3mm^2^ tissue samples at near-single-cell resolution. Each sample was processed individually, yielding high-resolution spatial bead expression matrices. H&E-stained sections were obtained from serial sections adjacent to those used for Slide-seq spatial transcriptomics (typically within 2-5 sections).

### Data Preprocessing and Quality Control

Raw molecule count matrices were imported into a Python (v3.10.18) environment with custom scripts, and gene/barcode metadata parsed from Slide-seq output files. Spatial coordinates were normalized per sample and integrated into the AnnData object. Spots with low gene complexity were filtered using sample-specific thresholds based on minimum gene counts, empirically determined to maximize retention of biologically meaningful beads while minimising background noise. To optimize relevant transcriptional outputs, mitochondrial (MT-) and ribosomal (RPL/RPS) RNA were regressed out prior to downstream analysis.

### mNSF: multi-sample non-negative spatial factorization

Given the relatively sparse bead-level transcript recovery in our curio seeker dataset, consistent with challenges reported for high-resolution bead-based spatial transcriptomic approaches, [37, 38], we applied multi-sample non-negative spatial factorization (mNSF) to identify spatially coherent gene programs. mNSF is a probabilistic deep generative model that learns low-dimensional latent factors capturing both gene expression variation and spatial structures. Separate per-sample models were initialized and then combined for joint training across all tissues. The model was configured with eight latent factors (L = 8) and a negative binomial likelihood to account for count data. Inducing points (∼100 per sample) were chosen by MiniBatchKMeans clustering of the rescaled spatial coordinates. Training datasets were built with a batch size of 512 spots per iteration. Models were trained for up to 100 epochs with early stopping applied when no relative improvement in loss was observed for >5 epochs.

### Fibroblast state determination

To resolve transcriptional states associated with spatial tissue organization, dimensionality reduction was performed using the top 2000 spatially variable genes (SVG), determined via Moran’s I calculations. In order to subset fibroblasts only for downstream heterogeneity analysis, fibroblast markers were evaluated across clusters, and beads with convincing non-fibroblast lineage signal were excluded (Supplemental Figure 4D,E,F). Diffusion pseudotime trajectory was employed to order fibroblasts along pseudotime, and PAGA to identify connectivity between nodes.

### Fibroblast state enrichment within mNSF-defined spatial niches

To evaluate associations between spatial molecular programs and inferred fibroblast transcriptional states, beads with assigned pseudotime states and dominant spatial factor identities were tabulated into state-by-niche contingency tables. For each state-niche combination, the expected bead count under statistical independence was calculated from the corresponding row and column marginal totals. Enrichment was quantified as the log2 ratio of observed to expected bead counts, with a pseudocount of 0.5 added to both values to stabilize estimates.

### Histological evaluation of patient supraspinatus tissues

Comparator and disease tendon biopsies were fixed in 10% neutral-buffered formalin for a minimum of 48 hours prior to processing for routine paraffin embedding. Tissues were sectioned at 5µm onto glass slides and baked at 60°C overnight in preparation for staining. Slides were deparaffinized to water via xylene and graded ethanol and stained with either hematoxylin and eosin (H&E), or immunofluorescence using primary antibodies as follows: Periostin 1:200 (R&D systems, #NBP2-45371) Collagen 1a1 1:400 (R&D systems, #67288-1), THBS4 1:100 (abcam, #ab263898). H&E images were acquired on a MOTIC slide scanner (Leica Biosystems), and immunofluorescent images with a VS200 whole slide scanner (Evident Scientific). Microscopy images were processed using OlyVIA (v5.1). Brightness and contrast adjustments were applied uniformly across each image, and fluorescence channels pseudocolored for visualization purposes.

### Statistical Methods

#### Proteomics

Peptide and protein identifications were made with a maximum false discovery rate of 1% and 2 unique peptides were required to confirm protein presence. Data was further analyzed using Perseus (v2.0.11) and R (v4.3.2).

#### Fibroblast state enrichment

Statistical associations were evaluated using two-sided Fisher’s exact tests comparing each state–niche combination with all remaining state and niche assignments. P values were adjusted for multiple testing using the Benjamini–Hochberg false discovery rate procedure.

## Acknowledgements

We are grateful to Dr Yalda Ashraf Kharaz for technical support with handling of samples for mass spectrometry analysis. Generative artificial intelligence tools, including ChatGPT (OpenAI) and Claude (Anthropic), were used to assist with development and troubleshooting of Python scripts for spatial transcriptomic data analysis.

The authors declare no conflict of interest.

## Funding Statement

This research was supported by a Novartis Institute for Biomedical Research Global Scholars Program awarded to SGD. SGD also received funding from Arthritis UK (22425 & 23263). KSM and AH received funding from the Kennedy Trust for Rheumatology Research and Arthritis UK Tissue Biology Platform. Research at the Nuffield Department of Orthopaedics, Rheumatology and Musculoskeletal Sciences, University of Oxford is supported through the National Institute for Health Research Oxford Musculoskeletal Biomedical Research Centre. The views expressed are those of the authors and not necessarily those of the National Health Service and the national Institute for Health Research of the Department of Health.

## Ethics Approval

The University of Oxford Research Governance & Ethics Assurance approved the protocol for this study. Ethical approval for the use of adult tissues for this study was granted by the Oxford Musculoskeletal Biobank (24/SC/0224). Full written informed consent according to the Declaration of Helsinki was obtained from all patients.

## Data and Code Availability

The proteomics data is deposited in PRIDE (http://www.ebi.ac.uk/pride/), at the European Bioinformatics Institute and will be made available prior to publication.

Raw sequencing data will have been deposited in the National Center for Biotechnology Information (NCBI) Gene Expression Omnibus (GEO) prior to publication.

The python notebooks and custom scripts used for spatial transcriptomic data processing, analysis, and visualization will be made publicly available through GitHub and archived on Zenodo prior to publication.

## Notes

### Competing Interest Statement

The authors have declared no competing interest.

