## Supplemental Figures for "Spatial Remodeling Programs Associate with Distinct Fibroblast States in Human Rotator Cuff Tendinopathy"

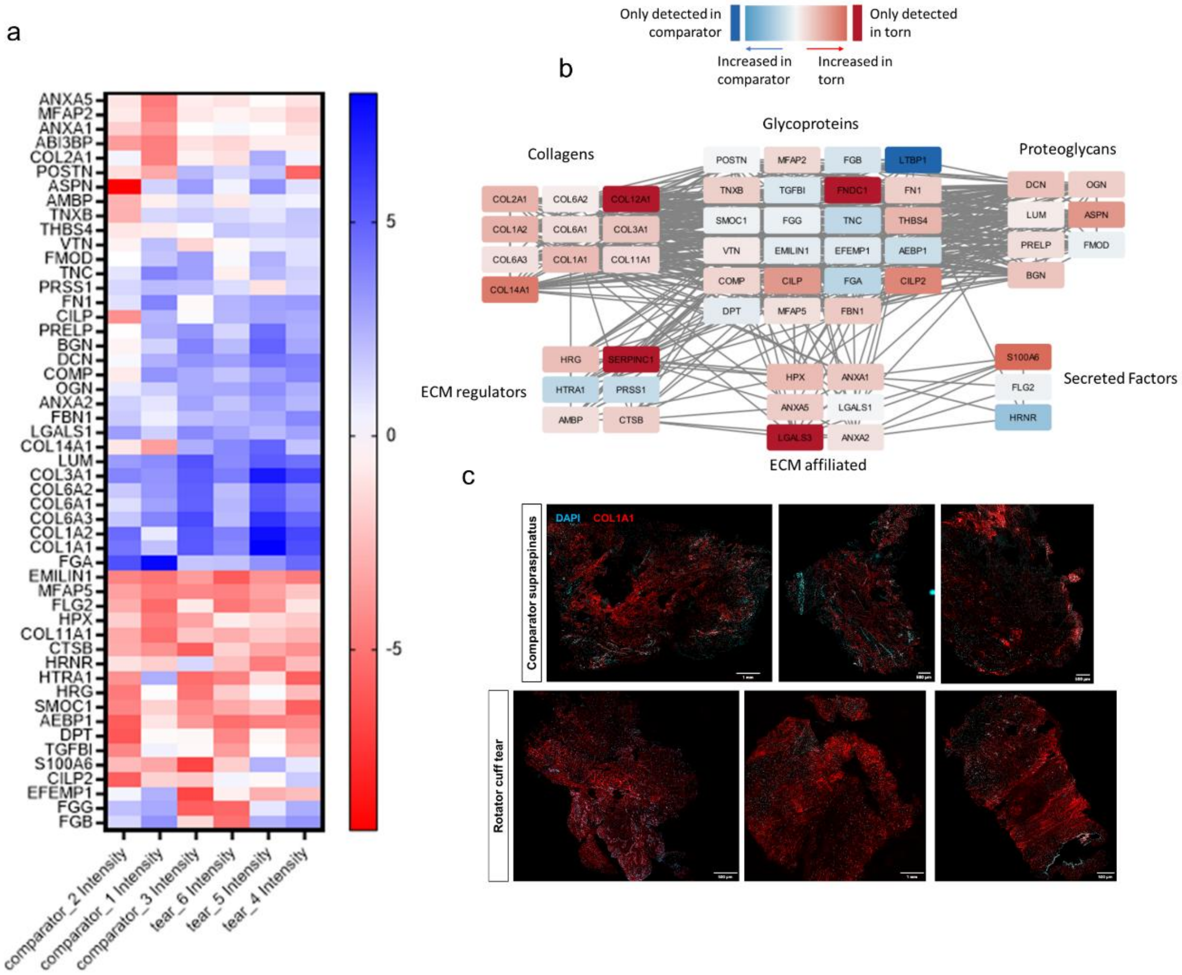


**Figure S1 | Proteomic characterisation of comparator vs disease supraspinatus tendon.**

a) Heatmap of differentially abundant proteins identified by label-free quantitative proteomics of individual tendon samples. Columns are individual samples (comparator, n = 3; disease, n = 3), ordered by clinical condition. Rows are proteins meeting the differential-abundance criteria. Only proteins detected in more than three samples are shown. Color shows relative protein abundance.

b) Matrisome protein-protein association network of proteins differentially detected between comparator and torn (disease) tendon. Nodes are grouped by matrisome category: collagens (left), ECM glycoproteins (center), proteoglycans (upper right), ECM regulators (lower left), ECM-affiliated proteins (lower center) and secreted factors (lower right). Edges show [protein–protein associations; state the source and confidence threshold, e.g. STRING]. Node color shows the direction and specificity of detection: dark blue and dark red, proteins detected exclusively in comparator or torn tendon respectively; lighter shades, proteins detected in both conditions but enriched in comparator (blue) or torn (red) tendon.

c) Immunofluorescence of COL1A1 (red) and nuclei (DAPI, cyan) in comparator (top row) and disease (bottom row) tendon sections. Scale bars as indicated. COL1A1 and THBS4 were selected for validation based on their differential proteomic detection and their independent identification as marker genes of the F01 (collagen organization) and F02 (remodeling) spatial programs, respectively (**Figure 2**).

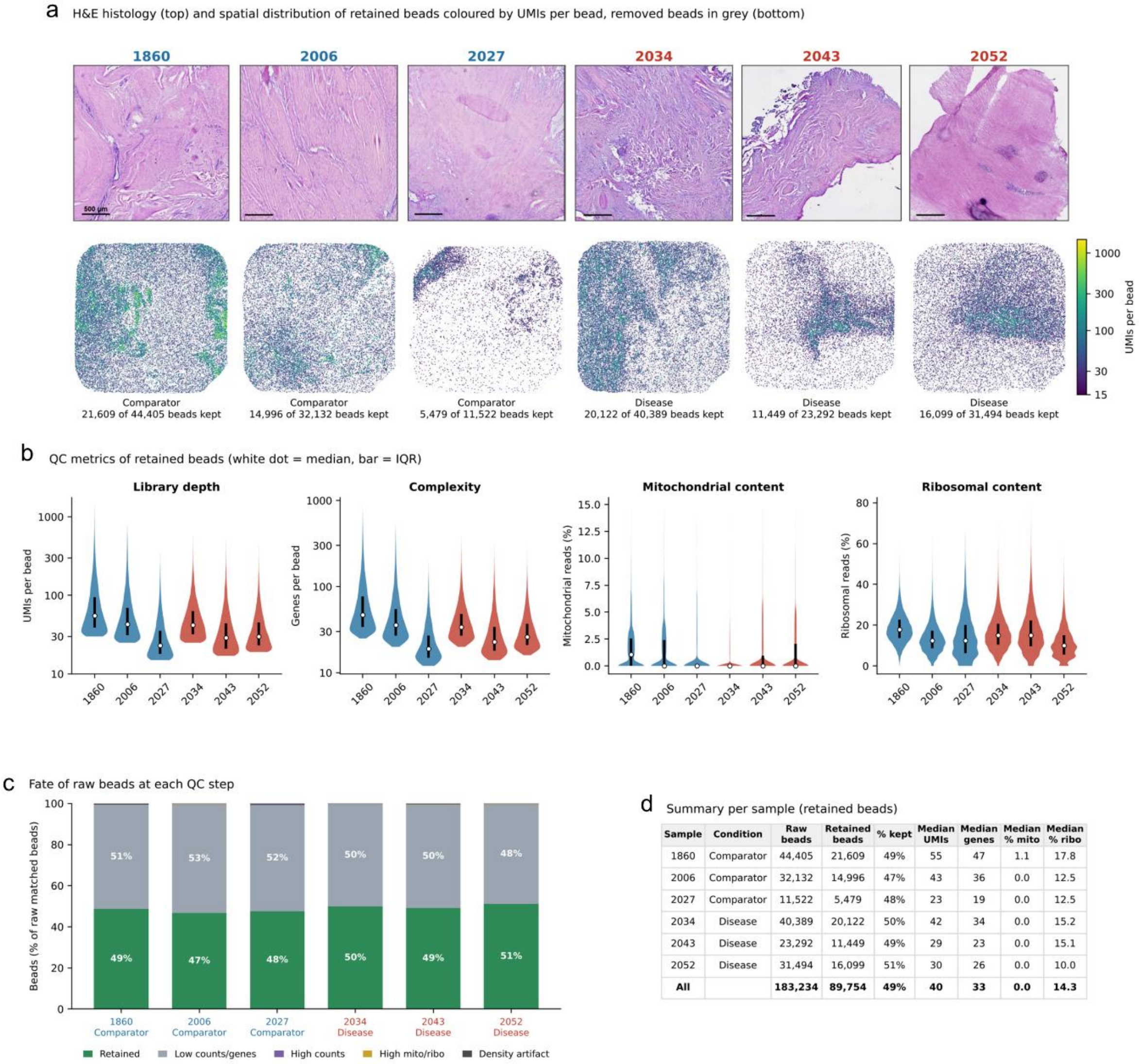


d Summary per sample (retained beads)

| Sample | Condition | Raw beads | Retained beads | % kept | Median UMIs | Median genes | Median % mito | Median % ribo |
|---|---|---|---|---|---|---|---|---|
| 1860 | Comparator | 44,405 | 21,609 | 49% | 55 | 47 | 1.1 | 17.8 |
| 2006 | Comparator | 32,132 | 14,996 | 47% | 43 | 36 | 0.0 | 12.5 |
| 2027 | Comparator | 11,522 | 5,479 | 48% | 23 | 19 | 0.0 | 12.5 |
| 2034 | Disease | 40,389 | 20,122 | 50% | 42 | 34 | 0.0 | 15.2 |
| 2043 | Disease | 23,292 | 11,449 | 49% | 29 | 23 | 0.0 | 15.1 |
| 2052 | Disease | 31,494 | 16,099 | 51% | 30 | 26 | 0.0 | 10.0 |
| **All** | | **183,234** | **89,754** | **49%** | **40** | **33** | **0.0** | **14.3** |

**Figure S2 | Quality control of spatial transcriptomic data from human supraspinatus tendon.**

a) Representative H&E-stained tissue (top row) and spatial maps of Curio Seeker beads (bottom row) for each of the six samples (comparator: 1860, 2006, 2027; disease: 2034, 2043, 2052). Scale bars, 500 µm. Each point represents one bead. Beads retained after QC are colored by log-scaled UMIs per bead (color bar). Beads removed by QC are shown in grey. The number of beads kept out of all raw matched beads is given under each map.

b) Distributions of QC metrics for retained beads in each sample. From left to right: UMIs per bead, genes detected per bead (both on a log scale), and the percentage of UMIs from mitochondrial and ribosomal genes. Violins show the full distribution. The white dot marks the median and the black bar the interquartile range.

c) Fate of raw matched beads in each sample. The stacked bars show the percentage of beads retained or removed. Each removed bead is assigned to the first filter it failed, in order: density artifact; low counts or genes (below the sample’s minimum UMI or gene threshold); high counts (above the sample’s maximum UMI threshold); high mitochondrial or ribosomal content.

d) Per-sample summary: raw and retained bead numbers, the percentage of beads kept, and the median UMIs, genes, % mitochondrial reads and % ribosomal reads per retained bead.

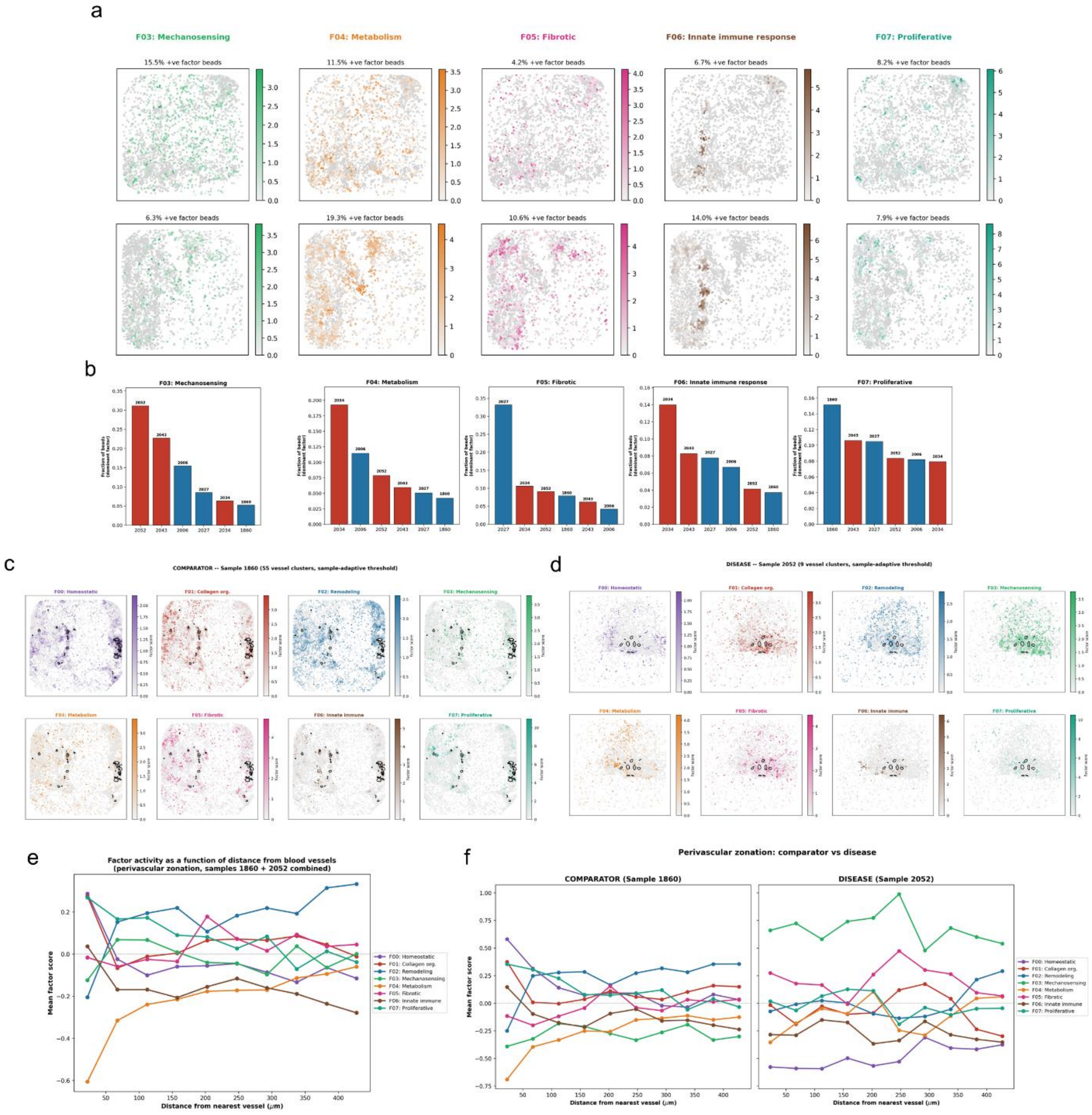


### Figure S3 | Spatial organization of mNSF programs

a) Representative spatial maps of the F03 mechanosensing, F04 metabolism, F05 fibrotic, F06 innate immune response and F07 proliferative programs in a comparator section (sample 2006, top row) and a disease section (sample 2034, bottom row). Each bead is colored by factor activity (color bars, scale set independently for each map). Percentages show the proportion of beads in the section for which the indicated program was the dominant mNSF factor.

b) Per-sample fraction of beads for which each program was the dominant factor (the highest-scoring mNSF factor). Bars are ordered within each program and labeled by sample ID; comparator is shown in blue and disease in red (comparator $n = 3$, disease $n = 3$).

c) Spatial maps of all eight mNSF programs (F00–F07) in comparator sample 1860 and disease sample 2052

d). Beads are colored by factor score. Black outlines mark blood vessels, inferred from clusters of beads expressing endothelial marker genes (PECAM1, VWF, CDH5, CLEC14A, ERG) and detected with a sample-adaptive spatial clustering threshold (55 vessel clusters in 1860; 9 in 2052).

e) Mean activity of each program as a function of distance from the nearest vessel (perivascular zonation), for samples 1860 and 2052 combined. Beads were grouped into ~45 µm distance bins. The dashed line marks a mean factor score of 0.

f) As in (e), shown separately for comparator (sample 1860, left) and disease (sample 2052, right). 1 coordinate unit corresponds to 3 µm (3 × 3 mm tissue).

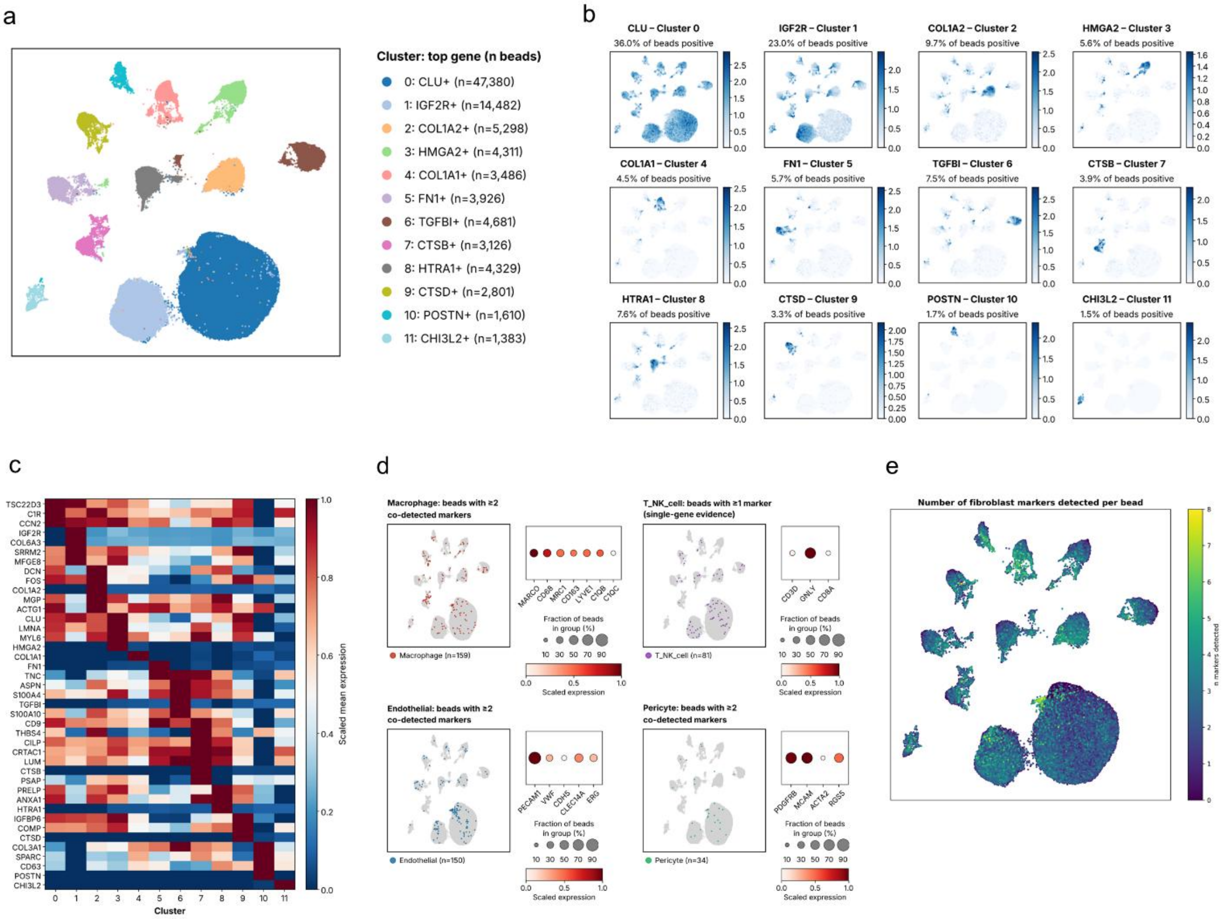


### Figure S4 | Whole-tissue clustering and fibroblast subsetting.

a) UMAP of 96,813 beads from the whole tissue (comparator, n = 3 samples; disease, n = 3 samples), embedded using 2,018 spatially variable genes (Moran’s I), followed by Harmony batch correction across samples. Leiden clustering (resolution 0.15) identified 12 clusters, labelled by their top marker gene, with bead counts in the key.

b) Feature plots on the UMAP showing expression of the top marker gene of each cluster. Panel titles give the percentage of beads positive for the gene (overall / within the cluster).

c) Heatmap of the top 10 differentially expressed genes per cluster. Color shows mean expression per cluster, scaled from 0 to 1 for each gene.

d) Non-fibroblast beads flagged for exclusion from the fibroblast subset, highlighted on the UMAP, with dot plots of their marker genes. Dot size shows the fraction of beads expressing the gene and color the scaled expression. Beads were flagged by co-detection of marker genes as shown. e) Fibroblast marker detection per cluster: mean and median number of markers detected per bead, and the percentage of beads with at least one, two or three markers.
